# Genomic diversity and divergence in two widespread hybridizing species of field crickets

**DOI:** 10.64898/2026.12.09.772710

**Authors:** Alyson H. Emery, Alberto Aleman, Michael S. Grapin, Ella K. Mathews, Katherine Golden, Elise Gellman, Emily C. Moore, Thomas J. Firneno, Erica L. Larson

## Abstract

Repeated hybridization between two divergent lineages can result in highly variable outcomes. These outcomes arise from the genetic variation in source populations, though this variation is rarely quantified systematically. Here, we examine intraspecific variation in two cricket species surrounding a classic field cricket hybrid zone in the eastern United States. We found that both species show some latitudinal population structure, though it is subtle overall. We identified previously undescribed introgression in our northernmost study locations, where the hybrid zone is narrowest. We characterized multiple genomic regions of differentiation and found 270 associated genes, with outlier genes significantly enriched on chromosomes 4, 10, 12, and 13. Many of these genes have functional roles in male seminal fluid, sperm/egg interactions, and the female postmating response, making them candidates for contributing to reproductive isolation as postmating prezygotic barriers between these species.

## Introduction

A central question in speciation research is whether the outcomes of hybridization are predictable (Abbott et al. 2013; Peñalba et al. 2024; Hunnicutt and Schumer 2026). A growing area of research uses replicate hybrid zones to evaluate the repeatability of the outcomes of hybridization, assuming that consistent patterns of restricted introgression should reflect shared reproductive barriers and that this variable introgression is due either to genetic drift or to environmental differences between sampled populations (Culumber et al. 2012; Larson et al. 2014; Nadeau et al. 2014; Mandeville et al. 2015; Bay et al. 2019; Calfee et al. 2020; Westram et al. 2021; Semenov et al. 2025; Nocchi et al. 2026). Yet, several studies have questioned the assumption that reproductive barriers will have consistent patterns of introgression in natural populations (Harrison and Larson 2016; Moran et al. 2021). Modeling approaches have found variable hybridization outcomes despite consistent selection on barrier loci (Mandeville et al. 2019; McFarlane et al. 2024), and a comparison between genetic barriers mapped in the lab and regions of restricted introgression in hybrid zones found remarkably little overlap (Frayer and Payseur 2024). These studies highlight a key challenge in understanding the predictability of hybridization outcomes: that they depend on the standing genetic variation of source populations, which is rarely systematically quantified.

Source populations of hybridizing species may meet in secondary contact at a single location that then expands, resulting in a broadly uniform hybrid zone. Alternatively, species may meet at different locations; each independent contact involving source populations with a unique demographic history, potentially leading to greater genetic heterogeneity within the zone (Harrison 1990). These multiple contacts are likely when species expand from refugia (Hewitt 1996, 2000, 2011; Shafer et al. 2010) or meet in small patches, either because they are associated with distinct habitats (mosaic hybrid zone, Harrison 1986) or because dispersal is patchy (mottled hybrid zone, Hauffe and Searle 1993). In all secondary contact scenarios, local adaptation is expected to affect traits related to reproductive isolation (Butlin and Faria 2024).

Populations adjacent to the hybrid zone might also vary in the extent of gene flow they contribute and receive, depending on their distance from the hybrid zone and the surrounding geography (Macholán et al. 2007). Hence, as source-population ranges expand or contract, hybrid zones may move, leaving a trail of introgression in their wake (Arntzen et al. 2017; Wielstra et al. 2017; Natola et al. 2023). Altogether, the demographic histories and standing genetic variation of source populations, as well as the patterns of intra- and interspecific gene flow, can lead to different hybridization outcomes; assessing these factors is key to understanding hybridization outcomes, particularly across wide-ranging hybrid zones.

The field crickets *Gryllus pennsylvanicus* and *Gryllus firmus* are closely related sister species (∼0.8 mya; Maroja et al. 2024) that form a well-documented hybrid zone in the eastern United States. Their hybrid zone stretches from New England to the southern U.S. along the eastern edge of the Appalachian Mountains (Harrison and Arnold 1982; Willett et al. 1997,Larson et al. 2013b). *Gryllus pennsylvanicus* occurs in inland and upland areas northwest of the hybrid zone, and *G. firmus* occurs in coastal and lowland areas southeast of the hybrid zone (Harrison 1979; Harrison and Arnold 1982). These crickets likely diverged in allopatry before coming into secondary contact in multiple independent locations (Willett et al. 1997,Maroja et al. 2009a).

The most striking reproductive barriers between these species occur after mating, but before fertilization (postmating prezygotic barriers). *Gryllus firmus* females mated to *G. pennsylvanicus* males lay few eggs, none of which are fertilized, while the reciprocal cross produces viable and fertile F1 hybrids (Harrison 1983; Larson et al. 2012). Other reproductive barriers vary by region, suggesting local adaptation; the two species experience geographically variable temporal isolation, with southern populations of *G. firmus* hatching earlier than those of *G. pennsylvanicus*, misaligning their life cycles (Harrison 1985). They also exhibit geographically variable habitat isolation, as they reproduce on distinct soil substrates in certain parts of their range but not in others (Rand and Harrison 1989a; Ross and Harrison 2002, 2006, Larson et al. 2013b; Byerly et al. 2023).

Here, we describe the genome-wide variation within and between *G. pennsylvanicus* and *G. firmus* across a large geographic span along their hybrid zone. We reconstructed their demographic histories, examined the intra- and interspecific genetic diversity and differentiation of both species, and observed 1) clear interspecific genetic structure, 2) high genetic diversity and low intraspecific genetic structure over a long, variable geographic area, 3) potential interspecific gene flow in some locations, and 4) key genomic regions of differentiation between species with genes related to reproductive isolation.

## Materials and Methods

### Sampling, DNA extraction, and sequencing

In the fall of 2022 and 2023, we sampled crickets from allopatric locations of *G. pennsylvanicus* and *G. firmus* spanning the length of their hybrid zone (**Figure 1A**). We captured crickets by hand in suburban and rural areas by searching under debris and preserved their tissues in RNAlater. Additionally, we sampled *G. rubens*, another cricket species that co-occurs with *G. pennsylvanicus* and *G. firmus*, to serve as an outgroup for downstream analyses. In total, we collected 37 *G. pennsylvanicus*, 39 *G. firmus*, and 4 *G. rubens* from 14 sampling locations (**Table S1**).

**Figure 1.**
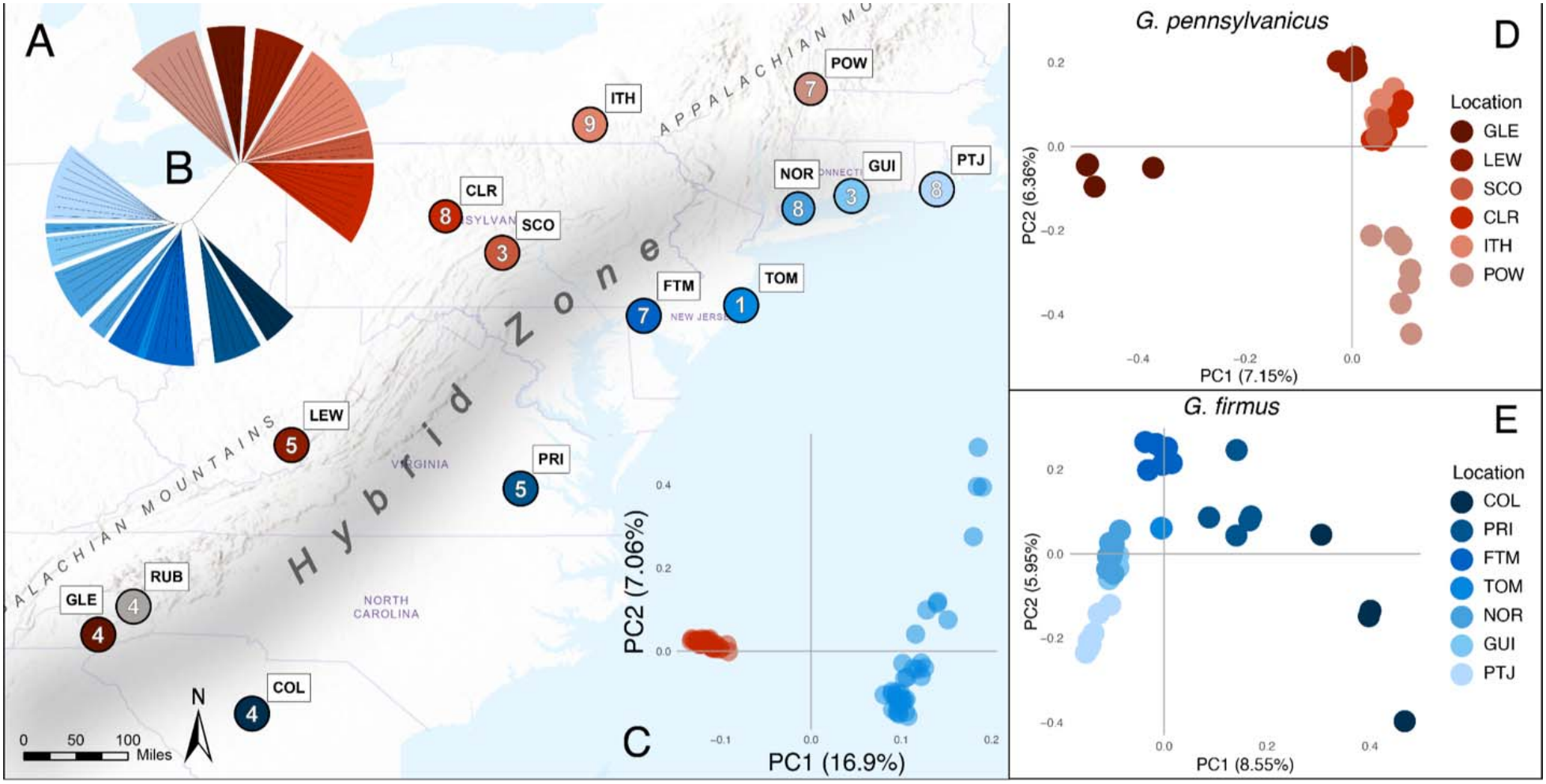
Population structure along the length of the hybrid zone of *G. pennsylvanicus* and *G. firmus*. **A)** Map of sampling locations for this study. Three-letter codes are shown next to each sampling location, and the number of samples is indicated within each circle. **B)** Neighbor-joining (NJ) tree with branches for each individual and color corresponding to sampling location. Aside from three northern *G. firmus* locations, the NJ tree split all sampling locations into clearly distinct groups. **C)** Principal component analysis (PCA) including individuals from both species, in which points represent individuals and colors denote species. The strongest clustering separated species (PC1). **D)** PCA of *G. pennsylvanicus*. The most distinct locations for *G. pennsylvanicus* are Pownal, Vermont (POW), and Glenville, North Carolina (GLE). Lewisburg, West Virginia (LEW), also forms a cluster, though it is more similar to the remaining central locations. **E)** PCA of *G. firmus*. Locations clustered based on geography, with most sampling locations occurring in distinct clusters.

We extracted genomic DNA from the femur of each cricket with a Nucleospin Tissue Kit (Macherey-Nagel, Germany). We included an RNA digestion following the manufacturer’s recommendations and eluted genomic DNA in a final volume of 100 µL. We quantified and assessed DNA quality using a NanoPhotometer™ (Implen, Germany) and agarose gel electrophoresis. Once we verified sample quality, we used an Illumina DNA Prep Kit (Illumina, USA) with IDT for Illumina DNA/RNA UD Indexes™ to prepare libraries for whole-genome sequencing. We quantified the libraries using a Qubit™ 4.0 Fluorometer (Thermo Scientific, USA) and evaluated insert sizes with a TapeStation™ 2200 (Agilent, USA). Novogene™ performed three paired-end sequencing runs across multiple platforms, as detailed in **Table S2**.

### Data processing and genotyping

We cleaned raw reads from adapters using TRIMMOMATIC 0.39 (Bolger et al. 2014), mapped the paired, cleaned reads to the nuclear and mitochondrial genomes of *G. pennsylvanicus* (Grapin et al. 2026) using BWA-MEM 0.7.17 (Vasimuddin et al. 2019), and merged mapped reads for sample duplicates across sequencing runs. We evaluated mapping statistics with SAMtools 1.15.1 (Li et al. 2009) and discarded one *G. pennsylvanicus* and three *G. firmus* samples with coverage below 55%. The remaining samples had mean sequencing coverage of 84% and depth of 60×.

We used ANGSD 0.93 (Korneliussen et al. 2014) to call genotypes and create two datasets. The flags “-doPost 1 -gl 1 -doMajorMinor 1 -domaf 1 -doGeno 4 -minMapQ 20 -minQ 20” remained constant between the two datasets. In the first dataset, we retrieved hard-called biallelic SNPs with a minimum p-value of 1e^−6^, then removed SNPs with missing data or located in the mitogenome using VCFtools 0.1.16 (Danecek et al. 2011). In the second dataset, we called all SNPs and invariant sites (i.e., without a SNP p-value cutoff) to estimate diversity, divergence, and introgression metrics; we also removed data mapped to the mitogenome from this dataset.

### Population structure

We used nuclear SNPs to estimate the most likely number of genetic clusters across all samples and assess each sample’s membership to these clusters using three approaches. First, we ran principal component analyses (PCAs) with Plink 1.90 (Purcell et al. 2007) for three datasets: 1) with all samples, 2) excluding *G. rubens*, and 3) within each focal species, retaining only the loci with no missing data and that remained variable in each dataset. Second, we built a neighbor-joining (NJ) tree for all *G. pennsylvanicus* and *G. firmus* samples using Plink (Purcell et al. 2007) and the R 4.5.2 package ape 5.7-1 (Paradis et al. 2004; R Core Team 2026). Third, we ran ADMIXTURE 1.3.0 (Alexander and Lange 2011) for all *G. pennsylvanicus* and *G. firmus* samples, tested cluster (*K*) values from 1 to 10, and selected the optimal *K* based on the lowest cross-validation error. We confirmed that cross-validation identified the optimal number of clusters as two (*K* = 2) and used *Q*-scores as an admixture index for each sample; we considered individuals with 0.01 ≤ Q ≤ 0.99 potentially admixed.

### Demographic reconstruction and past and present interspecific gene flow

We reconstructed changes in effective population sizes (N_e_) over time for each species and sampling location with Stairway Plot 2.1.2 (Liu and Fu 2020). We produced unfolded spectra for each species and sampling location—excluding Toms River, New Jersey (TOM), due to its low sample size (n = 1)—using the scripts freq.py and sfs.py (Martin 2025), with *G. rubens* as the outgroup. We chose a 1-year generation time and a mutation rate of 4.05e-9 mutations/base/generation (Maroja et al. 2024).

We compared mitochondrial haplotypes with nuclear data to detect mitonuclear discordance as an indicator of interspecific gene flow. To assign mitochondrial haplotypes, we sequenced 1,900 bp of the mitochondrial cytochrome oxidase I (COI) gene for our initial 80 samples plus 28 additional samples. We used the primer pair G. veletis COI F (Maroja et al. 2009a) and Eva/3372 (Simon et al. 1994), following the amplification protocol described in Larson (2013b). We used a 20 µL PCR with final concentrations of 1X GoTaq buffer, 0.25X dNTPs, 0.5X of each primer, 0.025X Taq polymerase, and 40-500 ng DNA. We cleaned the PCR products using a 1:10 dilution of ExoSAP-IT™ Express (Thermo Fisher Scientific, USA), quantified the cleaned PCR product using a Qubit™ 4 Fluorometer (Thermo Fisher Scientific, USA), then normalized our samples and sequenced them on an Applied Biosystems 3730XL DNA Analyzer (Thermo Fisher Scientific, USA) at the University of Arizona Genetics Core with an additional internal primer, cricketCOI.595 (Larson et al. 2013b). We trimmed low-quality regions and assembled a *de novo* consensus sequence using Geneious (Dotmatics™). Following Larson et al. (2013b), we reconstructed a phylogeny using MrBayes 3.2.7 (Huelsenbeck and Ronquist 2001) under a GTR+I+G model. We ran four chains for 100,000 generations, sampling every 10,000 generations and discarding the first 40,000 as burn-in. We constructed a 50% majority-rule consensus from the remaining trees, and rooted it with *G. rubens*. Complementarily, we constructed maximum-likelihood trees of sampling-location splits and admixture events using TreeMix 1.13 (Pickrell and Pritchard 2012). We tested trees with migration events (*m*) from 0 to 10, rooted at *G. rubens*, and accounted for linkage using 1,000 SNPs per block. We selected the optimal tree topology and number of migration events based on the data’s accumulated variance.

Finally, we applied ABBA-BABA statistics to detect potential gene flow between *G. pennsylvanicus* and *G. firmus* sampling locations. The null hypothesis of this test expects an equal number of alleles shared with a less-related donor (P3) in one sister-clade group (P1) versus another (P2). By calculating the frequency of alleles shared between P1 and the donor and comparing it with the frequency shared between P2 and the donor, we can determine whether gene flow has potentially occurred from P3 into P1 or P2. For our purposes, we used *G. rubens* as the outgroup species (O), estimated Patterson’s *D* using each sampling location as the recipient taxon (P2), polarized it with all remaining conspecifics (P1), and grouped all individuals from the opposite species as the donor taxa (P3). We calculated allele frequencies from the script freq.py (Martin 2025) and computed *D* in R using a block-jackknife approach to estimate variance. We repeated the analysis for each sampling location and examined all possible combinations of ingroup (P1), recipient (P2), and donor (P3) taxa.

### Genetic diversity and differentiation, gene characterization, and diagnostic markers

We used the script popgenWindows.py (Martin 2025) to measure F_ST_, D_XY_, and π in 50-kb sliding windows between species and among sampling locations (within and between species). We calculated the net nucleotide differences (D_a_ = D_XY_ - mean π) and the means and medians for each metric between sampling locations using R. We removed the sampling location TOM (Toms River, New Jersey) from these analyses due to its low sample size (n = 1). To identify regions of differentiation and characterize overall divergence, we identified 1% D_a_ outlier windows between species, since D_a_ has been shown to be a proxy that is broadly consistent across taxa for the degree of reproductive isolation between lineages (Orr 2005; Roux et al. 2016; Monnet et al. 2025). We calculated X-chromosome outliers separately from the autosomes to account for differences in population sizes and recombination rates on the X.

We intersected D_a_ outliers with the gene coordinates from the *G. pennsylvanicus* annotation (Grapin et al. 2026) using BEDTools 2.31.0 (Quinlan and Hall 2010). We tested outlier genes for enrichment of functional categories using Gene Ontology (GO) Biological Process (BP) terms (Gene Ontology Consortium et al. 2023) with the clusterProfiler 4.14.0 enricher function (Wu et al. 2021), setting a background gene set of all annotated genes and a Benjamini–Hochberg-adjusted p-value of 0.05 (Benjamini and Hochberg 1995).

Finally, we identified diagnostic markers that had fixed differences between *G. pennsylvanicus* and *G. firmus* using DiagnoSNPs 1.0 (Arce-Valdés 2021). We removed all potentially admixed samples (as described above, i.e., 0.01 ≤ *Q* score ≤ 0.99) and subset our data to test how the number of diagnostic markers varied depending on: 1) the breadth of our geographic sampling, 2) the number of individuals per sampling location, and 3) the total number of samples.

## Results

### Population structure

We assembled 276.74 M SNPs, with a mean missingness of 9.1% (**Table S3**). The SNP dataset comprised 98.47 M SNPs with no missing data. Across all population-structure analyses, the strongest genetic clustering separated the two species. The NJ tree split both species and most sampling locations into distinct groups (**Figure 1B**), aside from one individual from Norwalk, Connecticut (NOR) clustering within *G. firmus* from Guilford, Connecticut (GUI), and two individuals from Norwalk, Connecticut (NOR), and one individual from Toms River, New Jersey (TOM), clustering within *G. firmus* from Fort Mott, New Jersey (FTM). In the interspecific PCA, the two species formed distinct clusters, accounting for 16.9% of the data variance (PC1; **Figure 1C**). Samples of *G. firmus* were more dispersed along PC2 (7.06% of the variance) than those of *G. pennsylvanicus*. In the intraspecific PCAs, *G. pennsylvanicus* broadly clustered into three distinct groups. Most of the centrally located *G. pennsylvanicus* locations clustered together, while Pownal, Vermont (POW) and Glenville, North Carolina (GLE) formed their own clusters (**Figure 1D**). Within *G. firmus*, clustering followed a north-to-south pattern along the hybrid zone, with 3-4 broad clusters (**Figure 1E**). Central *G. firmus* locations (FTM, TOM) were transitional between the northern and southern locations, though they were more distinct in the NJ tree (**Figure 1B**). The southernmost *G. firmus* sampling locations, Columbia, South Carolina (COL), and Prince George, Virginia (PRI), grouped into two distinct clusters; the former (COL) was more distinct from other *G. firmus* locations in the interspecific PCA. Moreover, COL samples exhibited greater dispersion than those from other *G. firmus* sampling locations (**Figure 1E**). ADMIXTURE (**Figure 2**) indicated *K* = 2 as the optimal number of clusters, with each species assigned to a different cluster. At *K* = 4, we observed some intraspecific structure in each species (*K* = 2 through *K* = 5 are shown in **Figure S1**); additionally, *K* = 4 suggested gene flow among intraspecific locations.

**Figure 2.**
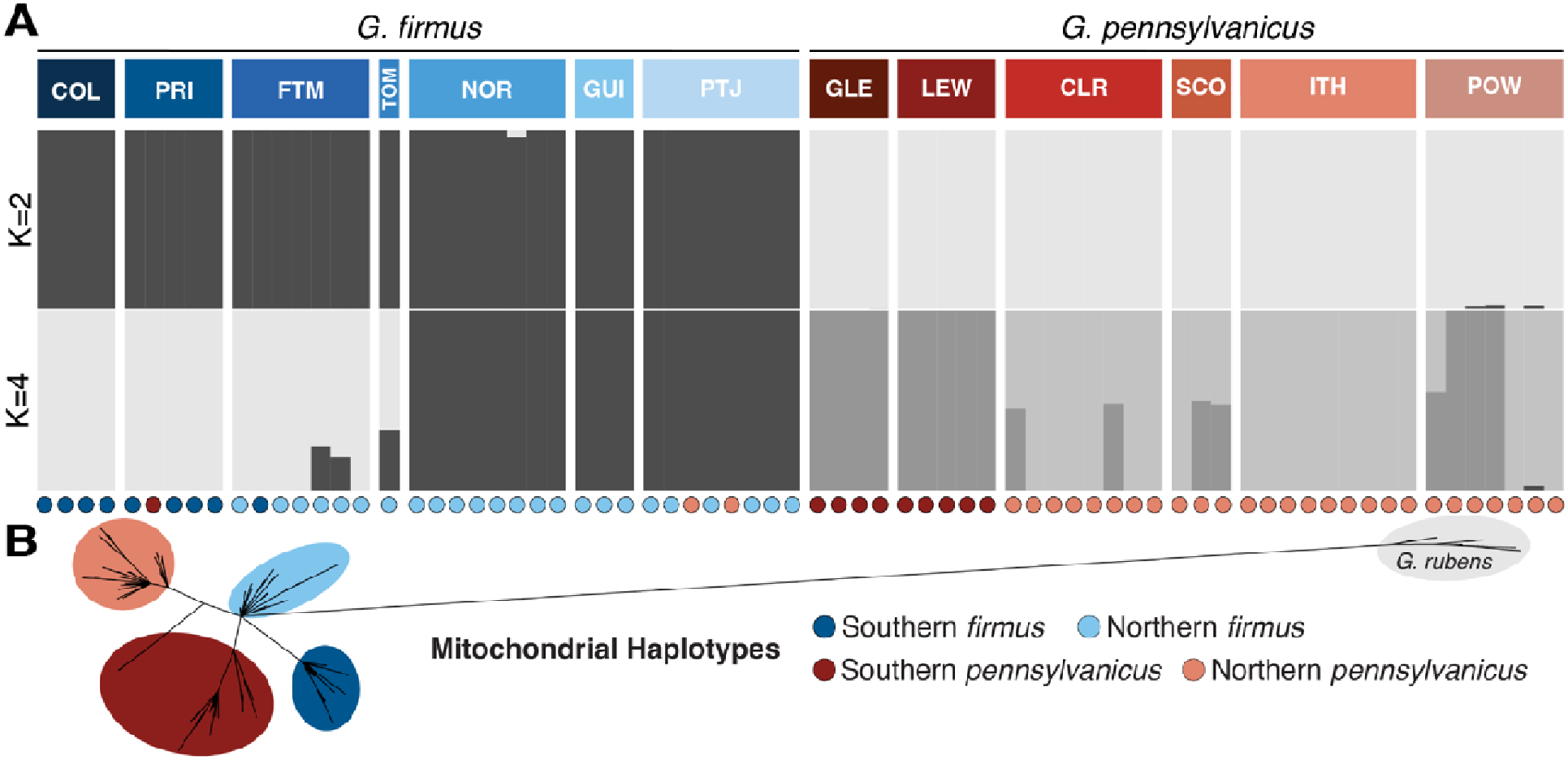
Genetic composition along the *G. firmus* × *G. pennsylvanicus* hybrid zone. **A)** Admixture plot for *K* = 2 (Optimal *K* based on lowest CV error) and *K* = 4; vertical bars represent individuals, genetic components are shown in grayscale, and sampling locations are in different colors, ordered from southwest (left) to northeast (right) in each species. Small colored circles (under ADMIXTURE) represent COI mitochondrial haplotypes for each individual based on the tree in panel B. In Pownal, Vermont (POW; *G. pennsylvanicus*), and Norwalk, Connecticut (NOR; *G. firmus*), four individuals were marginally admixed (*Q* scores between 0.018 and 0.037). At *K* = 4, the nuclear admixture broadly matched the south-to-north mitochondrial haplotype distribution. **B)** Phylogeny of the mitochondrial gene COI, reconstructed with MrBayes under a 50% majority consensus rule; plotted using iTOL 7 (Letunic and Bork 2024). Colored circles represent mitochondrial haplotypes. In Point Judith, Rhode Island (PTJ; *G. firmus*) and Prince George, Virginia (PRI; *G. firmus*), three individuals had mtDNA haplotypes from the opposite species.

### Demographic reconstruction and past and present interspecific gene flow

*Gryllus pennsylvanicus* and *G. firmus* showed similar fluctuations in historical effective population size (N_e_) through time (**Figure 3**). Both species had a large initial expansion ∼1 Ma, followed by two cycles of declines and recoveries between ∼0.7 and ∼0.2 Ma. The recovery following the most recent decline (∼0.2 Ma) suggested contemporary high N_e_. At the location level, N_e_ broadly followed the fluctuations seen in the species overall. Some sampling locations—with similar latitudes—showed consistent fluctuations, with northern trends more similar to each other than to southern, and vice versa. The southern locations, Columbia, South Carolina (COL), and Glenville, North Carolina (GLE), do not show evidence of the oldest bottleneck (∼0.7 Ma) seen in the species overall; instead, they show slow but steady growth over time without sudden expansions or contractions.

**Figure 3.**
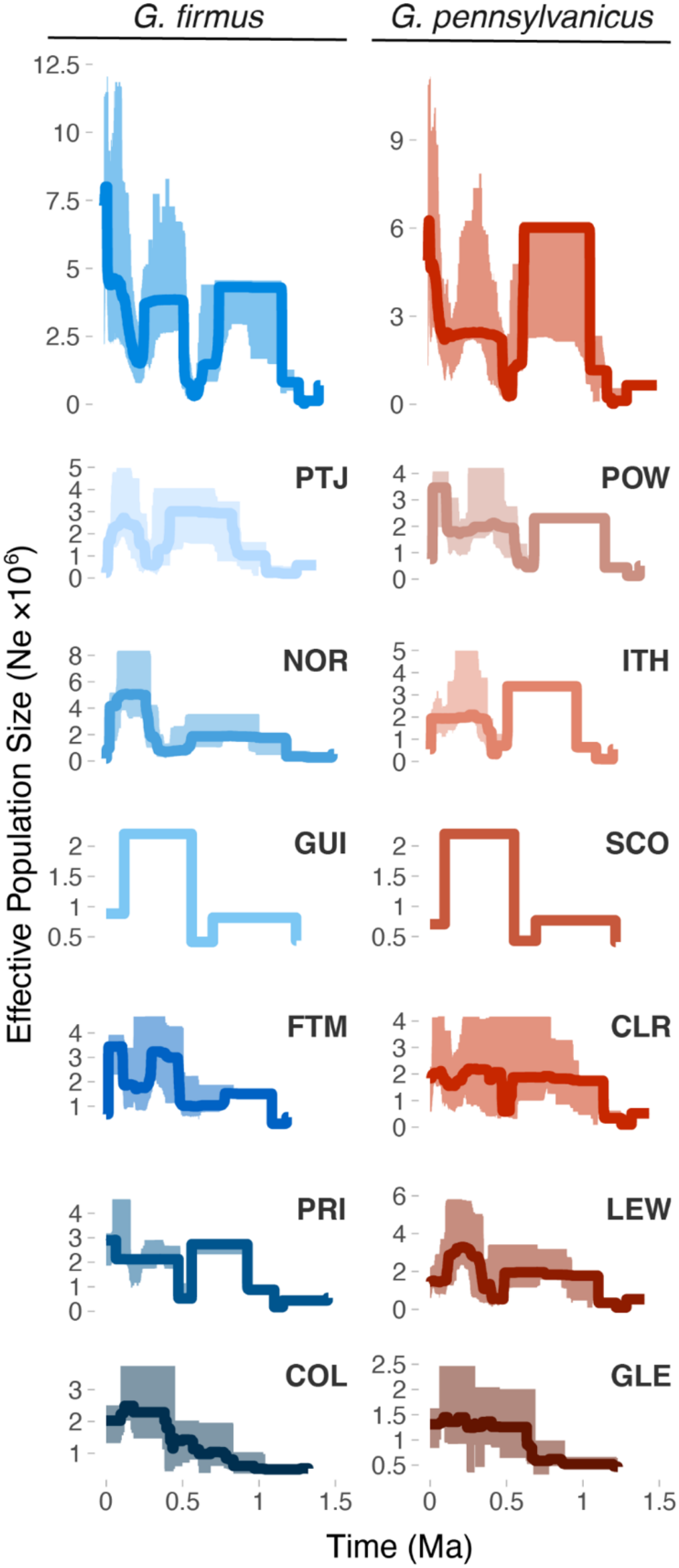
Historical effective population sizes (N_e_) for 2 *Gryllus* spp. from 12 sampling locations, reconstructed with Stairway Plot. An initial expansion event occurred at ∼1 Ma in both species, followed by two cycles of bottlenecks and expansions between ∼0.7 Ma and ∼0.2 Ma. N_e_ over time showed similar trends for species (top row) as for individual sampling locations (bottom six rows). Sampling locations had similar fluctuations by latitude, though the magnitude of these changes varied.

The mtDNA phylogeny (COI) yielded a tree with four groups, each comprising conspecific samples from distinct geographic regions: 1) northern *G. pennsylvanicus*, 2) southern *G. pennsylvanicus*, 3) northern *G. firmus*, and 4) southern *G. firmus* (**Figure 2B**). This topology is consistent with the literature (Willett et al. 1997,Maroja et al. 2009a,Larson et al. 2013b). When comparing nuclear Q scores with mitochondrial haplotypes, three individuals had mitonuclear discordance (**Figure 2A**). Two *G. firmus* individuals from Point Judith, Rhode Island (PTJ) had northern *G. pennsylvanicus* mitochondrial haplotypes, and one *G. firmus* individual from Prince George, Virginia (PRI) had a southern *G. pennsylvanicus* haplotype (**Figure 2A**). We found no mitonuclear discordance in the opposite direction (i.e., nuclear *G. pennsylvanicus* with a *G. firmus* mitochondrial haplotype). None of the samples with mitonuclear discordance had Q scores indicative of admixture.

TreeMix split *G. pennsylvanicus* and *G. firmus* into two distinct clades with a broadly consistent intraspecific topology (**Figures 3B**, **S3**). Overall support for migration events (*m*) was low, with *m* = 0 explaining ∼99.2% of the data variance. Gene flow from *G. firmus* into *G. rubens* (outgroup species) was suggested at *m* = 1, explaining an additional ∼0.4% of the variance. When *m* was increased, most migration events were attributed to gene flow between *G. firmus* locations. Migration between *G. pennsylvanicus* and *G. firmus* was not suggested until *m* = 5; however, it only explained an additional 0.09% of the variance.

ABBA-BABA suggested interspecific gene flow at some sampling locations (**Figure 4A**). This potential interspecific gene flow was concentrated in our northernmost locations, where the hybrid zone is narrowest. In *G. pennsylvanicus*, Pownal, Vermont (POW) had high support (D = 0.042) for being a recipient of gene flow between species, while in *G. firmus*, the locations Point Judith, Rhode Island (PTJ) and Norwalk, Connecticut (NOR) had some support for being recipients of gene flow between species (D = 0.055 and 0.054, respectively). These results were consistent with the ADMIXTURE plot, in which four samples from locations with higher D-statistics had admixed Q scores of up to 0.037 (**Figure 2A**). Columbia, South Carolina (COL) and, to some extent, Prince George, Virginia (PRI) had highly negative D scores when compared to other *G. firmus* locations (−0.139 and −0.039, respectively) (**Figure 4A**); across ABBA-BABA triplets, when these southern locations were P1, D was consistently higher at any given P2 (**Figure S2**).

**Figure 4.**
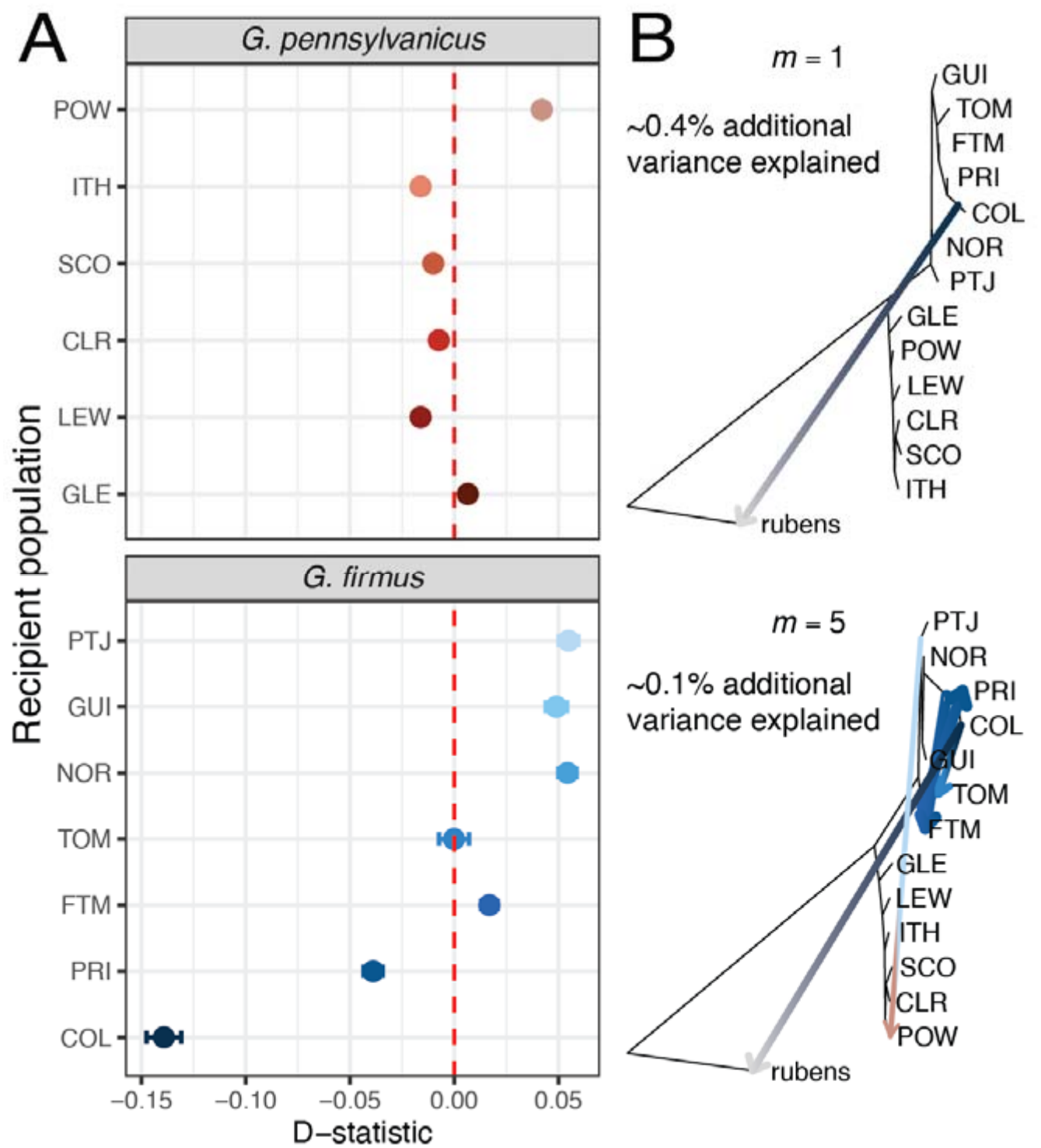
Potential interspecific gene flow between sampling locations. **A)** Patterson’s D for each potential recipient location, plotted north to south for each species. Potential interspecific gene flow was detected in the northern region of the hybrid zone; D-statistics suggest that the *G. pennsylvanicus* location Pownal, Vermont (POW) and the *G. firmus* locations Point Judith, Rhode Island (PTJ), Guilford, Connecticut (GUI), and Norwalk, Connecticut (NOR) potentially receive gene flow from the opposite species. The southern *G. firmus* locations, Columbia, South Carolina (COL) and Prince George, Virginia (PRI), showed distinctly negative D-statistics. **B)** Two TreeMix phylogenies with arrows between branches indicating potential historic migration events. Each arrow is colored as a gradient, with the assigned colors for each source location transitioning to the recipient location’s color. Arrow thickness indicates the strength of each event. Zero migration events (*m* = 0) explained ∼99.2% of the data variance. The migration event with the most support (*m* = 1) indicated migration from southern *G. firmus* location Columbia, South Carolina (COL) into *G. rubens* accounted for ∼0.4% of the variance. The first migration event between *G. pennsylvanicus* and *G. firmus* occurred at *m* = 5, from Point Judith, Rhode Island (PTJ), into Pownal, Vermont (POW).

### Genetic diversity and divergence, gene characterization, and diagnostic markers

Based on ∼90% of the genome (1.70 of 1.86 Gb), net nucleotide differentiation between species (D_a_) was 0.0040, ranging from 0.0033 (*G. pennsylvanicus* POW – *G. firmus* NOR) to 0.0055 (*G. pennsylvanicus* SCO – *G. firmus* COL; **Figure 5**). Differentiation among sampling locations within species was similar (*G. pennsylvanicus* D_a_ = ∼0.0009; *G. firmus* D_a_ = ∼0.0011), and COL (*G. firmus*) showed consistently high D_a_ values compared to all locations of both *G. pennsylvanicus* and *G. firmus* (**Figure 5**). The mean relative differentiation between species (F_ST_) was 0.14 and ranged from 0.11 (*G. pennsylvanicus* ITH – *G. firmus* GUI) to 0.19 (*G. pennsylvanicus* GLE – *G. firmus* COL). Genetic diversity (π) was similar in *G. pennsylvanicus* (0.015) and in *G. firmus* (0.016). The X chromosome was more divergent and less diverse between species (D_a_ = 0.0040, mean π = 0.0084) than the autosomes (D_a_ = 0.0029, mean π = 0.0180).

**Figure 5.**
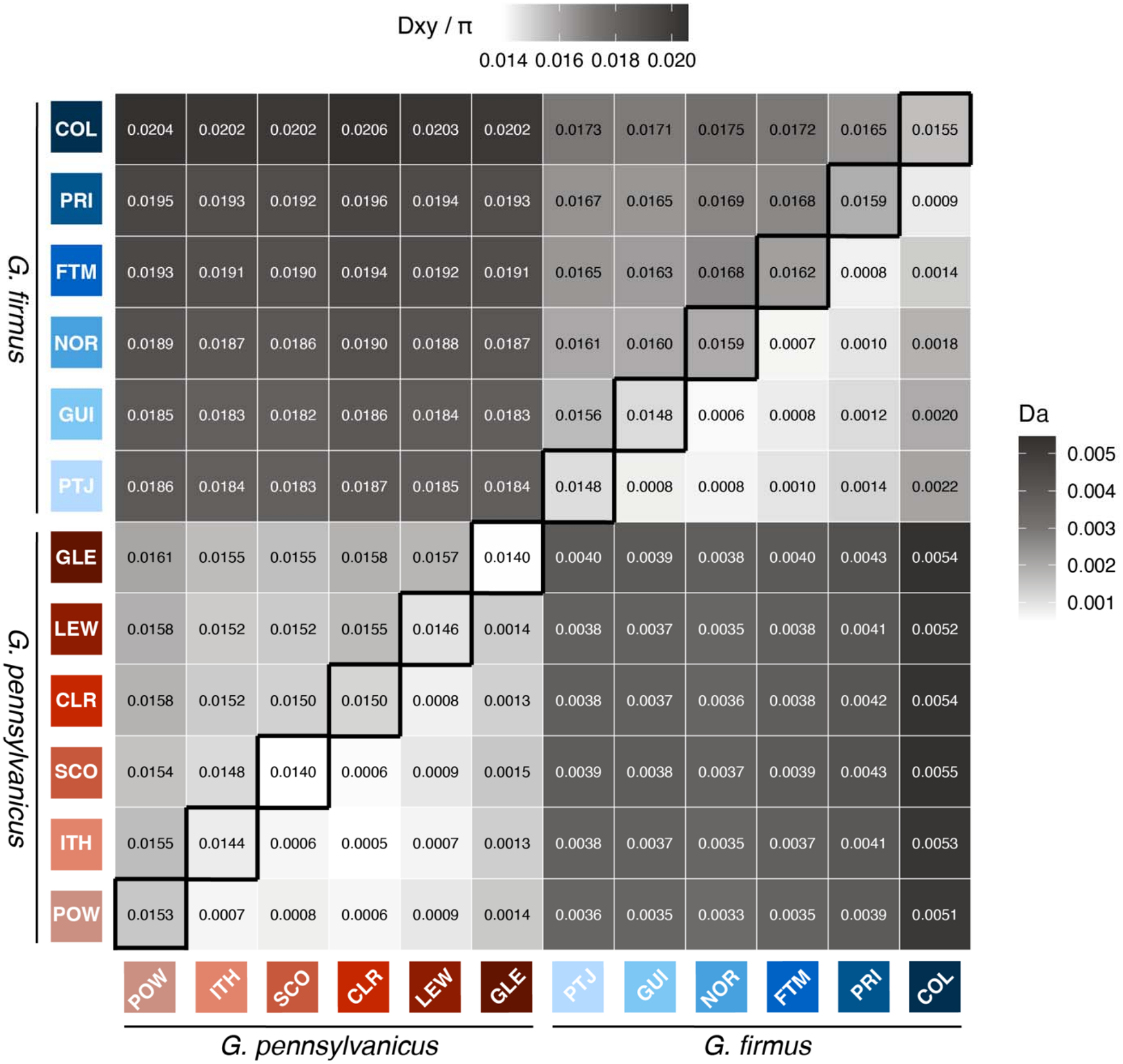
Genetic diversity and differentiation within and between two *Gryllus* species. Genetic diversity (π) by sampling location is shown on the diagonal within black-outlined boxes, pairwise D_XY_ is above, and D_a_ (D_XY_ - π_avg_) below the diagonal, respectively. The strongest differentiation (greater D_a_ and D_XY_) occurred between species. Genetic diversity (π) was slightly higher in *G. firmus* than in *G. pennsylvanicus*.

We identified 340 D_a_ outliers between species (**Figure 6**); 40 of those intersected with 270 genes. Chromosomes 4, 10, 12, and 13 were significantly enriched for highly differentiated genes (hypergeometric test, *P< 0.05, **Figure S4**). The X chromosome had the second-highest count of highly differentiated genes, but it had no more than expected by chance. We did not find any specific biological process enriched among D_a_ outliers (**Figure S5**), but 36 genes were strong candidates for contributing to the egg-laying and fertilization barriers between species (**Table S4**). At least seven genes encode male accessory gland proteins that are likely secreted and transferred to females as part of the seminal fluid, including the ejaculatory bulb-specific protein *EbpIII*. Several genes encode secreted enzymes commonly associated with seminal fluid or the female reproductive tract, including esterases, glycosidases, lipid-processing enzymes, immune-associated proteins, and secreted peptides. Other genes were also associated with sperm development, motility, and fertilization. Four genes were associated with female reproductive tract development, egg maturation, egg-laying, and female postmating response, including two genes associated with Juvenile Hormone (*Tcjhe*, *Kr-h1*).

**Figure 6.**
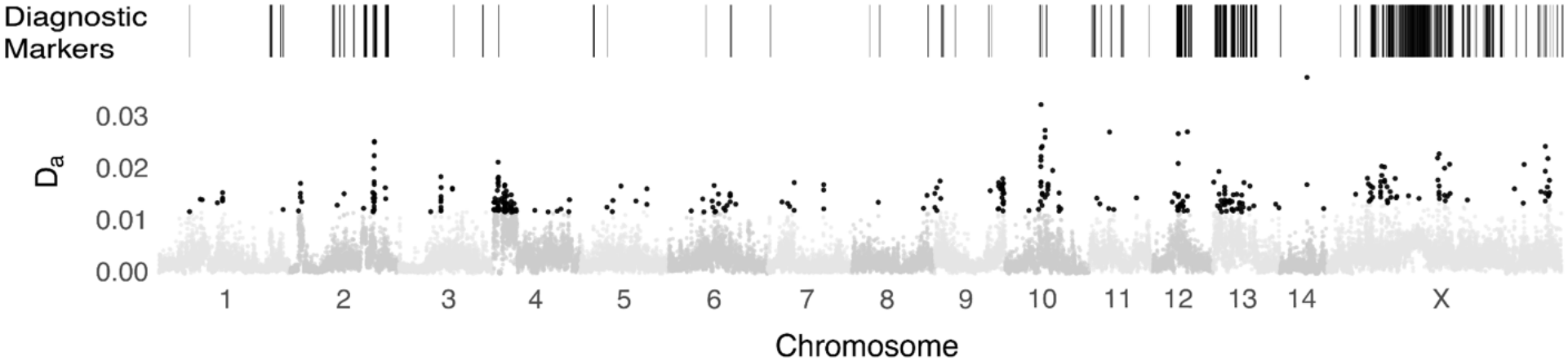
Genome-wide differentiation and diagnostic markers between *G. pennsylvanicus* and *G. firmus*. Net nucleotide differentiation between species (D_a_) calculated in 50-kb sliding windows; grayscale and black dots represent the genomic background and the top 1% outliers, respectively. Diagnostic markers (top) were derived from SNP data and denote fixed differences between *G. pennsylvanicus* and *G. firmus*. The most diagnostic markers occurred on chromosomes 13, 12, 2, and X.

We identified 5,326 diagnostic markers throughout the genome (**Figure 6**). The highest numbers of markers occurred on chromosomes 13 (1,617), 12 (1,399), 2 (806), and the X (796). Changes in the breadth of our geographic sampling did not impact the number of markers detected (**Figure S6**). The most impactful factor was the total number of individuals included in the analysis, which had a nonlinear effect on the number of diagnostic markers but began to plateau at around 40 individuals (**Figure** S7).

## Discussion

Predicting the outcomes of hybridization has been a major focus of recent hybrid zone research (Abbott et al. 2013; Peñalba et al. 2024; Hunnicutt and Schumer 2026). While many factors influence the structure and patterns of gene flow in hybrid zones, we still know surprisingly little about how differences in standing genetic variation in source populations influence hybrid zone dynamics. Using a classic hybrid zone between *G. pennsylvanicus* and *G. firmus*, we examined intraspecific population structure, N_e_ changes over time, and potential interspecific gene flow at sampling locations outside the hybrid zone. We also assessed genome-wide differentiation between species and identified compelling candidate genes that may underlie key reproductive barriers.

### Minimal intraspecific population structure along the length of the hybrid zone

Despite sampling locations spanning a broad range where both local selective pressures and reproductive barriers vary geographically (Larson et al. 2013b), we found surprisingly little population structure within each species. This minimal within-species clustering suggests high intraspecific gene flow among locations, consistent with the large effective population sizes of these species (Broughton and Harrison 2003; Maroja et al. 2024). We distinguished higher-resolution genetic structure, with our nuclear results suggesting ∼3 clusters within *G. pennsylvanicus* and ∼3–4 clusters within *G. firmus*. Previous mitochondrial COI sequencing identified four haplotypes, which we also observed, with northern and southern clades within each species (Willett et al. 1997,Maroja et al. 2009a,Larson et al. 2013b).

*Gryllus pennsylvanicus* and *G. firmus* show very similar levels of intra- and interspecific differentiation; however, in pairwise comparisons among sampling locations, *G. firmus* had slightly greater D_XY_ among sampling locations (**Figure 5**). We observed the greatest pairwise differences when comparing with southern *G. firmus*. Higher genetic diversity in southern populations has been observed in many different European and North American species, and Hewitt (2001) suggested this may reflect more refugia and a complex evolutionary history of range expansions and contractions in the south (i.e., the “Southern Comfort” hypothesis)— historical N_e_ reconstructions also support this hypothesis. Alternatively, there may be more pairwise differences among *G. firmus* because some major life-history traits vary across its latitudinal range, with species varying from one to multiple generations per year in the south and transitions in diapause obligacy and timing (Harrison 1979, 1985; Weissman and Gray 2019).

### Multiple historical bottlenecks and undescribed introgression in the northern region of the hybrid zone

Demographic reconstruction of species’ historical population sizes showed an initial expansion around 1 Ma, which likely represents their speciation event (Bock et al. 2023; Maroja et al. 2024). Following this expansion, each species had two major cycles of bottlenecks and expansions, potentially reflecting climate-related events. The Mid-Pleistocene transition (∼1.25 to ∼0.7 Ma) marked a substantial shift in Quaternary climate-cycle behavior, lengthening cycles and increasing the intensity of glacials and interglacials (Ehlers et al. 2011). The suitable habitat for *Gryllus* likely contracted during the glacial (MIS 18), then expanded during the interglacial (MIS 17); similar climate-related patterns were observed in other orthopterans (Chapco and Litzenberger 2002). The second major cycle of bottlenecks and expansions in *G. pennsylvanicus* and *G. firmus* (∼0.2 Ma) resulted in a substantial increase in N_e_, possibly enhancing their present-day high diversity and gene flow.

We found evidence of interspecific gene flow into sampling locations previously assumed to be non-admixed, mostly in the north. In the northern region of the hybrid zone, the two species appear synchronously, rather than in mid and southern latitudes where there is some temporal isolation (Harrison 1985). Habitat heterogeneity is also greater in the north, with sandy glacial deposits that can serve as dispersal corridors for *G. firmus* (Harrison 1986,Rand and Harrison 1989b). Therefore, gene flow between species may occur more frequently in the north.

Supporting this point, Larson et al. (2013a, 2014) found more evidence of interspecific gene flow in the northeast than at mid-latitudes. We also observed mitonuclear discordance in the north, suggesting historical introgression. Because of a one-way fertilization barrier, F1 hybrids can form only from *G. pennsylvanicus* mothers (Harrison 1983; Larson et al. 2012). Finding *G. pennsylvanicus* mtDNA on *G. firmus* nuclear backgrounds suggests mitochondrial capture (Toews and Brelsford 2012; Good et al. 2015; Zozaya et al. 2025), which could have arisen in *G. firmus* from rare but repeated historical hybridization (Harrison et al. 1987). In Point Judith, Rhode Island (PTJ), (Larson et al. 2013b) observed the same pattern of mitonuclear discordance in 2010, suggesting that this mitochondrial discordance has persisted for over a decade.

While we observed elevated D-statistics in northeastern locations of *G. firmus*, there may be alternative explanations beyond interspecific gene flow. When we included two southern *G. firmus* locations (COL and PRI) with highly negative D as ingroup (P1) taxa, we observed higher D across recipient locations (P2), including northern *G. firmus* locations (**Figure S2**). It is possible that the highly negative D values for those ingroup taxa could inflate D for the recipient locations. Alternatively, balancing selection could favor polymorphisms in northern locations, thereby elevating ABBA patterns and, in turn, D estimates (Smith and Hahn 2024). Together with the subtle intraspecific population structure, this possible explanation suggests that future research should investigate local adaptation in these locations. Despite this, the congruent results among ADMIXTURE, ABBA-BABA, and TreeMix support introgression into Pownal, Vermont (POW) and that interspecific gene flow has likely occurred in the north.

Unexpectedly, TreeMix suggested gene flow from *G. firmus* into *G. rubens* in our southern sampling locations. *Gryllus rubens* produces a trilling song, which is distinct from the chirping song *G. firmus* produces (Weissman and Gray 2019). Since crickets use species-specific song for mate attraction and sexual signaling (Fitzpatrick and Gray 2001; Gray et al. 2016; Hennig et al. 2016), we had not expected trilling and chirping crickets to hybridize. However, Bigelow (1960) did report successful hybridization in the lab between trilling *G. rubens* and chirping *G. veletis*. Hybridization can occur between behaviorally isolated species when one species is rare and they choose the only available mates (the “desperation hypothesis”, Hubbs 1955). It is also possible that the signal of introgression between *G. firmus* and *G. rubens* comes from another cricket species closely related to *G. rubens* that we have not sampled (“ghost introgression”, Ottenburghs 2020). Sequencing the genomes of other closely related *Gryllus* species would help us disentangle patterns of introgression within the genus (Weissman and Gray 2019; Gray et al. 2020; Gonçalves et al. 2026).

### Few regions of elevated divergence point to candidate barrier genes

We identified diagnostic genetic markers that were fixed between species and validated both our sample size and geographic sampling strategy through multiple subset iterations. Consistent with the lack of intraspecific structure, we found that including sampling locations over larger or smaller geographic areas did not impact the number of diagnostic markers we detected.

Instead, the number of individuals in the analysis was the primary factor affecting our recovery of diagnostic markers. This result is unsurprising given the nature of detecting diagnostic markers: as sample sizes increase, the variation recovered in each group increases, resulting in fewer but more accurate markers. We saw a plateau in the number of recovered markers between 40 and 50 individuals (20 to 25 per species, Figure S7), indicating that while we likely did not detect all possible alleles, further sampling would only yield increasingly rare alleles.

While we identified outliers and diagnostic markers throughout the genome, a few chromosomes were more differentiated than others. Most diagnostic markers clustered on chromosomes 2, 12, 13, and the X, and D_a_ outliers were enriched on chromosomes 4, 10, 12, and 13. Previous research in this hybrid zone showed restricted introgression on chromosomes 13 and the X using ∼200 ancestry-informative markers—chromosome 13 in our study was previously named chromosome 14 (Larson et al. 2013a, 2014; Maroja et al. 2015; Gainey et al. 2018). The higher enrichment and elevated number of diagnostic markers on chromosomes 12 and 13 make them candidate regions for further research.

The X chromosome was more divergent and less diverse than the autosomes, and it contained a high number of diagnostic markers between species. There are several reasons heteromorphic sex chromosomes (X and Z) show elevated divergence (Presgraves 2008) and yield more diagnostic markers (McFarlane et al. 2020). Sex chromosomes do not recombine, except for the pseudoautosomal region, and have lower effective population sizes (Vicoso and Charlesworth 2009; Mank et al. 2010). Additionally, sex chromosomes can evolve faster when recessive beneficial mutations are exposed to selection in the heterogametic sex (Charlesworth et al. 1987). Therefore, sex chromosomes of closely related species often have low diversity and high differentiation relative to the rest of the genome (Irwin 2018; Henderson and Brelsford 2020; Natola and Irwin 2025).

Within D_a_ outlier windows across the genome, we found 36 genes with functional roles that may be related to egg-laying and fertilization barriers between *G. pennsylvanicus* males and *G. firmus* females (i.e., postmating prezygotic barriers) (Harrison 1983; Larson et al. 2012). Egg laying and fertilization in insects result from coordinated interactions among gametes, reproductive tracts, and their secretions (Howard et al. 2009; Pitnick et al. 2009). Of those 36 genes, 19 are associated with secreted proteins commonly found in male seminal fluid (Wigby et al. 2020) or female reproductive tract secretions (Thayer et al. 2024), which coordinate ovulation, sperm storage, and sperm/egg interactions (Wolfner 2009; Sirot et al. 2015). One gene in particular, *EbpIII*, is a major component of the *Drosophila melanogaster* mating plug (Lung and Wolfner 2001) and has been found to differ in abundance in species with postmating prezygotic barriers (Garlovsky and Ahmed-Braimah 2023). Earlier transcriptome and proteomic studies also found that male seminal fluid proteins are highly divergent between *G. pennsylvanicus* and *G. firmus* (Andrés et al. 2006, 2008, 2013). The other 17 genes are associated with sperm development and function, egg production, and sperm-egg interactions (Karr et al. 2009; White-Cooper et al. 2009). Notably, over 13% of the identified D_a_ outlier genes had functional roles consistent with postmating prezygotic barriers. Taken together, our results strongly support that postcopulatory traits can play an important role in divergence of these species, and these outlier genes are strong candidates for future tests of barriers to gene flow in the hybrid zone.

## Conclusion

North American field crickets were once considered a single, “exceedingly plastic” species (Rehn and Hebard 1915; Alexander 1957), but have since been split into 35 taxa (Weissman and Gray 2019). The focal species in this study, *G. pennsylvanicus* and *G. firmus*, differ phenotypically in ways that restrict mating in the lab and in the hybrid zone (Harrison 1983, 1985,Rand and Harrison 1989b; Ross and Harrison 2002, 2006,Maroja et al. 2009b, 2014; Larson et al. 2012, 2013a). These species are clearly distinct, and both species are surprisingly diverse, with low intraspecific differentiation along the hybrid zone despite its hundreds of kilometers in length. We identified key regions of differentiation for future studies of restricted introgression, as well as large portions of their genomes with little to no difference; indeed, decades of research in this system had failed to find any fixed differences between species (Harrison 1979, 1986; Harrison and Bogdanowicz 1997; Broughton and Harrison 2003). Using whole-genome sequencing, we found diagnostic genetic markers and high net nucleotide differentiation clustered in specific genomic regions. These genomic patterns suggest both species initially diverged from a highly diverse taxon, potentially in southern refugia where complex divergence histories are common in species with fluctuating populations during glacial cycling (Hewitt 2000). Overall, our results provide important context for understanding patterns of introgression within hybrid zones, and we believe similar studies will be invaluable for understanding the outcomes of hybridization and the evolution of reproductive isolation.

## Author Contributions <u>(CRediT)</u>

AHE: conceptualization, methodology, formal analysis, investigation, data curation, writing - original draft, writing - review and editing, visualization, project administration

AA: conceptualization, methodology, formal analysis, investigation, data curation, writing - original draft, writing - review and editing, visualization

MSG: methodology, formal analysis, investigation, data curation, visualization, writing - review and editing

EM: formal analysis, investigation, writing - review and editing KG: formal analysis, investigation, writing - review and editing EG: investigation, writing - review and editing

ECM: methodology, supervision, resources, writing - review and editing

TJF: methodology, investigation, supervision, resources, writing - review and editing

ELL: conceptualization, methodology, resources, visualization, writing - original draft, writing - review and editing, supervision, project administration, funding acquisition

## Data availability

Data for this paper can be found at NCBI GenBank (XXXX) and the ShortReads archive under Bioprojects XXXX and XXX. The code for this paper is available in the corresponding GitHub repository (XXXX) at XXXXX.

## Acknowledgments

Specimens from Shenandoah National Park were collected under a research permit (SHEN-2023-SCI-0019) issued to TJF. We would like to thank Scott Taylor, Jonathan Velotta, Anna Sher, and DU Ecology and Evolutionary Biology (DUEEBs) for providing critical feedback on our analyses and manuscript.

