## Supplementary Materials for "Genomic diversity and divergence in two widespread hybridizing species of field crickets"

**Table S1. Sampling locations for each species.** LOC = three-letter code for each sampling location; Location = city and state; Species = species identity based on geographic location and past sampling; Lat = latitude; Lon = longitude.

| **LOC** | **Location** | **Species** | **Years sampled** | **Sample number** | | **Lat** | **Lon** |
| --- | --- | --- | --- | --- | --- | --- | --- |
|  |  |  |  | **Females** | **Males** |  |  |
| ITH | Ithaca, NY | *G. pennsylvanicus* | *2010, 2024* | 3 | 6 | 42.26 | -76.30 |
| FTM | Fort Mott, NJ | *G. firmus* | *2022* | 4^1^ | 4 | 39.60 | -75.55 |
| PTJ | Point Judith, RI | *G. firmus* | *2010, 2024* | 5 | 3 | 41.36 | -71.48 |
| SCO | State College, PA | *G. pennsylvanicus* | *2004* | 2 | 1 | 40.48 | -77.52 |
| TOM | Toms River, NJ | *G. firmus* | *2010* | 3^2^ | 0 | 39.75 | -74.19 |
| GUI | Guilford, CT | *G. firmus* | *2010* | 0 | 3 | 41.27 | -72.67 |
| CLR | Clearfield, PA | *G. pennsylvanicus* | *2022* | 4 | 4 | 40.99 | -78.31 |
| POW | Pownal, VT | *G. pennsylvanicus* | *2022* | 4 | 4^3^ | 42.75 | -73.24 |
| PRI | Prince George, VA | *G. firmus* | *2022* | 2 | 3 | 37.21 | -77.26 |
| COL | Columbia, SC | *G. firmus* | *2022* | 1 | 3 | 34.08 | -80.99 |
| RUB | Asheville, NC | *G. rubens* | *2023* | 2 | 2 | 35.57 | -82.64 |
| GLE | Glenville, NC | *G. pennsylvanicus* | *2023* | 1 | 3 | 35.18 | -83.13 |
| NOR | Norwalk, CT | *G. firmus* | *2022* | 4 | 4 | 41.10 | -73.41 |
| LEW | Lewisburg, WV | *G. pennsylvanicus* | *2023* | 2 | 3 | 37.81 | -80.45 |
| ^1^ Fort Mott: 1 female dropped, ^2^ Toms River: 2 females dropped, ^3^ Pownal: 1 male dropped | | | | | | | |

**Table S2. Details of three sequencing runs including machine and lane information, targeted coverage, and number of samples per run.** All sequencing runs were paired-end with a 150 bp insert size. The first two runs were replicates of the same 48 samples, whereas the third run included 20 of the initial samples and 32 new samples. This gave us a total of 80 crickets sequenced.

| Run | Targeted Coverage | Sequencer | Lane Information | Number of samples |
| --- | --- | --- | --- | --- |
| 1 | 1.1X | Illumina HiSeq X Ten | Partial lane | 48 |
| 2 | 5.0X | Illumina NovaSeq X Plus | Partial lane | 48 |
| 3 | 9.6X | Illumina NovaSeq X Plus | Full 10B flow cell | 52 |

**Table S3. Sequencing metrics for each sample, including coverage, depth, mapping quality, and missingness*.***

| **Sampling ID** | **Species** | **Sampling location** | **Coverage** | **Depth (×)** | **Mapping quality** | **Missingness** |
| --- | --- | --- | --- | --- | --- | --- |
| EH089 | *G. pennsylvanicus* | ITH | 83.37 | 88.38 | 43.94 | 0.11 |
| EH094 | *G. pennsylvanicus* | ITH | 89.27 | 70.39 | 41.57 | 0.06 |
| EH113 | *G. pennsylvanicus* | ITH | 80.91 | 175.00 | 45.43 | 0.13 |
| EH127 | *G. pennsylvanicus* | ITH | 82.64 | 149.18 | 45.44 | 0.11 |
| EH135 | *G. pennsylvanicus* | ITH | 84.54 | 143.98 | 44.60 | 0.09 |
| ES019 | *G. firmus* | FTM | 84.84 | 28.97 | 43.38 | 0.08 |
| ES020 | *G. firmus* | FTM | 85.21 | 70.27 | 45.00 | 0.08 |
| ES021 | *G. firmus* | FTM | 89.04 | 160.13 | 43.48 | 0.05 |
| ES022 | *G. firmus* | FTM | 85.86 | 37.39 | 44.15 | 0.07 |
| ES028 | *G. firmus* | FTM | 87.85 | 23.19 | 40.34 | 0.06 |
| ES029 | *G. firmus* | FTM | 84.20 | 56.79 | 45.51 | 0.09 |
| ES031 | *G. firmus* | FTM | 85.98 | 22.92 | 41.58 | 0.07 |
| FB046 | *G. firmus* | PTJ | 82.72 | 40.50 | 45.38 | 0.10 |
| FB048 | *G. firmus* | PTJ | 82.85 | 40.47 | 45.11 | 0.10 |
| FB063 | *G. firmus* | PTJ | 81.44 | 75.71 | 44.87 | 0.11 |
| FB064 | *G. firmus* | PTJ | 86.98 | 115.60 | 43.89 | 0.06 |
| FB065 | *G. firmus* | PTJ | 86.18 | 64.17 | 41.58 | 0.07 |
| GUI50 | *G. firmus* | GUI | 82.33 | 19.22 | 41.60 | 0.11 |
| GUI52 | *G. firmus* | GUI | 78.68 | 19.95 | 44.10 | 0.14 |
| GUI55 | *G. firmus* | GUI | 84.55 | 28.23 | 42.16 | 0.08 |
| HO003 | *G. pennsylvanicus* | CLR | 88.91 | 62.72 | 41.34 | 0.06 |
| HO004 | *G. pennsylvanicus* | CLR | 87.10 | 55.32 | 42.40 | 0.07 |
| HO007 | *G. pennsylvanicus* | CLR | 84.11 | 22.78 | 41.74 | 0.11 |
| HO009 | *G. pennsylvanicus* | CLR | 86.89 | 180.44 | 44.76 | 0.07 |
| HO011 | *G. pennsylvanicus* | CLR | 86.54 | 71.32 | 43.81 | 0.07 |
| HO012 | *G. pennsylvanicus* | CLR | 86.88 | 90.78 | 44.37 | 0.07 |
| HO013 | *G. pennsylvanicus* | CLR | 87.28 | 53.71 | 42.28 | 0.07 |
| HO014 | *G. pennsylvanicus* | CLR | 86.18 | 126.34 | 44.91 | 0.07 |
| IM001 | *G. pennsylvanicus* | POW | 88.39 | 238.18 | 44.72 | 0.05 |
| IM002 | *G. pennsylvanicus* | POW | 87.66 | 96.87 | 43.66 | 0.06 |
| IM003 | *G. pennsylvanicus* | POW | 87.88 | 128.94 | 43.90 | 0.06 |
| IM004 | *G. pennsylvanicus* | POW | 83.40 | 55.35 | 43.51 | 0.11 |
| IM005 | *G. pennsylvanicus* | POW | 83.03 | 120.75 | 45.09 | 0.11 |
| IM006 | *G. pennsylvanicus* | POW | 87.87 | 241.13 | 44.02 | 0.06 |
| IM008 | *G. pennsylvanicus* | POW | 85.29 | 174.14 | 45.33 | 0.08 |
| IN002 | *G. firmus* | PRI | 83.04 | 37.52 | 43.93 | 0.09 |
| IN003 | *G. firmus* | PRI | 85.77 | 63.09 | 44.42 | 0.07 |
| IN004 | *G. firmus* | PRI | 82.01 | 24.20 | 40.48 | 0.11 |
| IN005 | *G. firmus* | PRI | 85.17 | 47.45 | 41.39 | 0.08 |
| IN006 | *G. firmus* | PRI | 81.11 | 22.88 | 44.82 | 0.11 |
| IT001 | *G. firmus* | COL | 83.26 | 23.50 | 44.46 | 0.09 |
| IT003 | *G. rubens* | RUB | 74.65 | 20.70 | 43.82 | 0.14 |
| IT004 | *G. firmus* | COL | 82.12 | 46.51 | 45.50 | 0.10 |
| IT005 | *G. firmus* | COL | 85.60 | 29.47 | 43.28 | 0.07 |
| IT006 | *G. firmus* | COL | 82.90 | 43.50 | 44.96 | 0.09 |
| ITH51 | *G. pennsylvanicus* | ITH | 86.90 | 50.58 | 38.32 | 0.09 |
| ITH54 | *G. pennsylvanicus* | ITH | 85.17 | 53.13 | 40.91 | 0.10 |
| ITH56 | *G. pennsylvanicus* | ITH | 80.13 | 39.66 | 42.12 | 0.15 |
| ITH58 | *G. pennsylvanicus* | ITH | 75.33 | 78.97 | 45.77 | 0.20 |
| JG008 | *G. rubens* | RUB | 73.57 | 11.28 | 43.43 | 0.15 |
| JG009 | *G. rubens* | RUB | 74.47 | 20.85 | 43.93 | 0.14 |
| LY001 | *G. pennsylvanicus* | GLE | 86.24 | 26.83 | 42.85 | 0.07 |
| LY003 | *G. pennsylvanicus* | GLE | 85.62 | 30.62 | 42.63 | 0.07 |
| LY004 | *G. pennsylvanicus* | GLE | 82.68 | 21.13 | 44.50 | 0.11 |
| LY005 | *G. pennsylvanicus* | GLE | 83.85 | 12.80 | 40.34 | 0.11 |
| LY006 | *G. rubens* | RUB | 80.00 | 18.55 | 42.88 | 0.09 |
| LZ001 | *G. firmus* | NOR | 85.91 | 37.96 | 44.07 | 0.07 |
| LZ002 | *G. firmus* | NOR | 87.63 | 59.90 | 43.64 | 0.05 |
| LZ003 | *G. firmus* | NOR | 81.68 | 38.69 | 45.68 | 0.11 |
| LZ005 | *G. firmus* | NOR | 82.40 | 26.41 | 44.92 | 0.10 |
| LZ020 | *G. firmus* | NOR | 85.81 | 27.75 | 43.67 | 0.07 |
| LZ021 | *G. firmus* | NOR | 83.56 | 44.76 | 44.84 | 0.09 |
| LZ022 | *G. firmus* | NOR | 86.91 | 42.93 | 43.79 | 0.06 |
| LZ023 | *G. firmus* | NOR | 88.19 | 61.76 | 43.07 | 0.05 |
| NJ11 | *G. firmus* | TOM | 79.81 | 8.17 | 38.71 | 0.14 |
| NM004 | *G. pennsylvanicus* | LEW | 93.50 | 34.28 | 33.85 | 0.08 |
| NM005 | *G. pennsylvanicus* | LEW | 85.78 | 20.75 | 41.97 | 0.08 |
| NM006 | *G. pennsylvanicus* | LEW | 83.51 | 13.56 | 42.27 | 0.11 |
| NM009 | *G. pennsylvanicus* | LEW | 88.35 | 21.90 | 40.32 | 0.06 |
| NM010 | *G. pennsylvanicus* | LEW | 88.47 | 22.98 | 40.57 | 0.06 |
| PTJ17 | *G. firmus* | PTJ | 82.51 | 25.32 | 44.67 | 0.10 |
| PTJ18 | *G. firmus* | PTJ | 72.65 | 7.56 | 43.75 | 0.21 |
| PTJ20 | *G. firmus* | PTJ | 78.04 | 18.85 | 45.24 | 0.15 |
| SC7 | *G. pennsylvanicus* | SCO | 83.92 | 38.12 | 43.26 | 0.11 |
| SC8 | *G. pennsylvanicus* | SCO | 87.50 | 66.78 | 41.61 | 0.07 |
| SC9 | *G. pennsylvanicus* | SCO | 86.83 | 55.64 | 41.85 | 0.08 |
| **Medians:** | | | **85.01** | **41.71** | **43.77** | **0.08** |

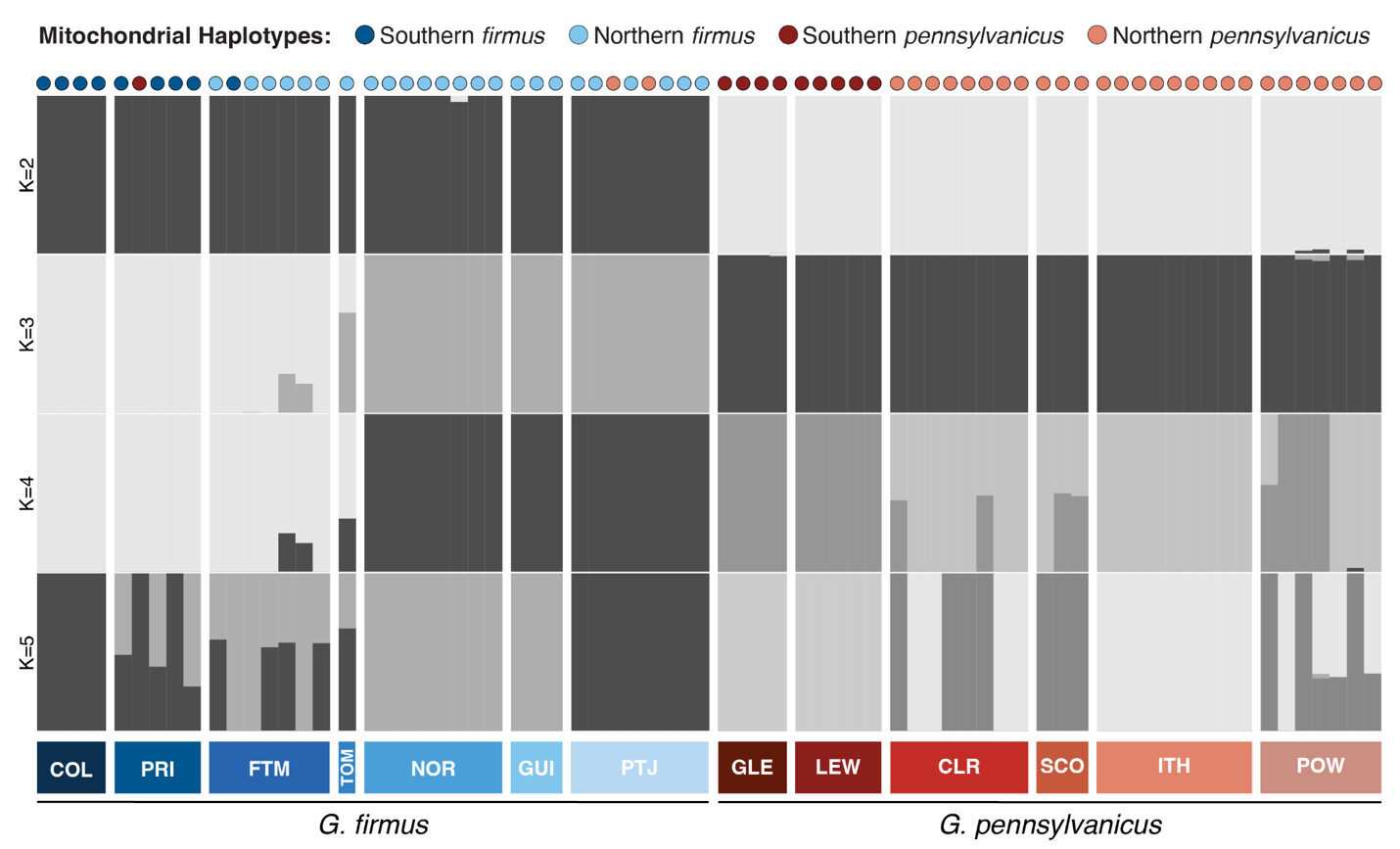

**Figure S1. ADMIXTURE for K = 2–5.** *K* = 2 was the optimal *K* based on the lowest CV error; vertical bars represent individuals, genetic components are shown in grayscale, and sampling locations are in different colors, ordered from southwest (left) to northeast (right) in each species. Colored circles (top of the figure) represent COI mitochondrial haplotypes.

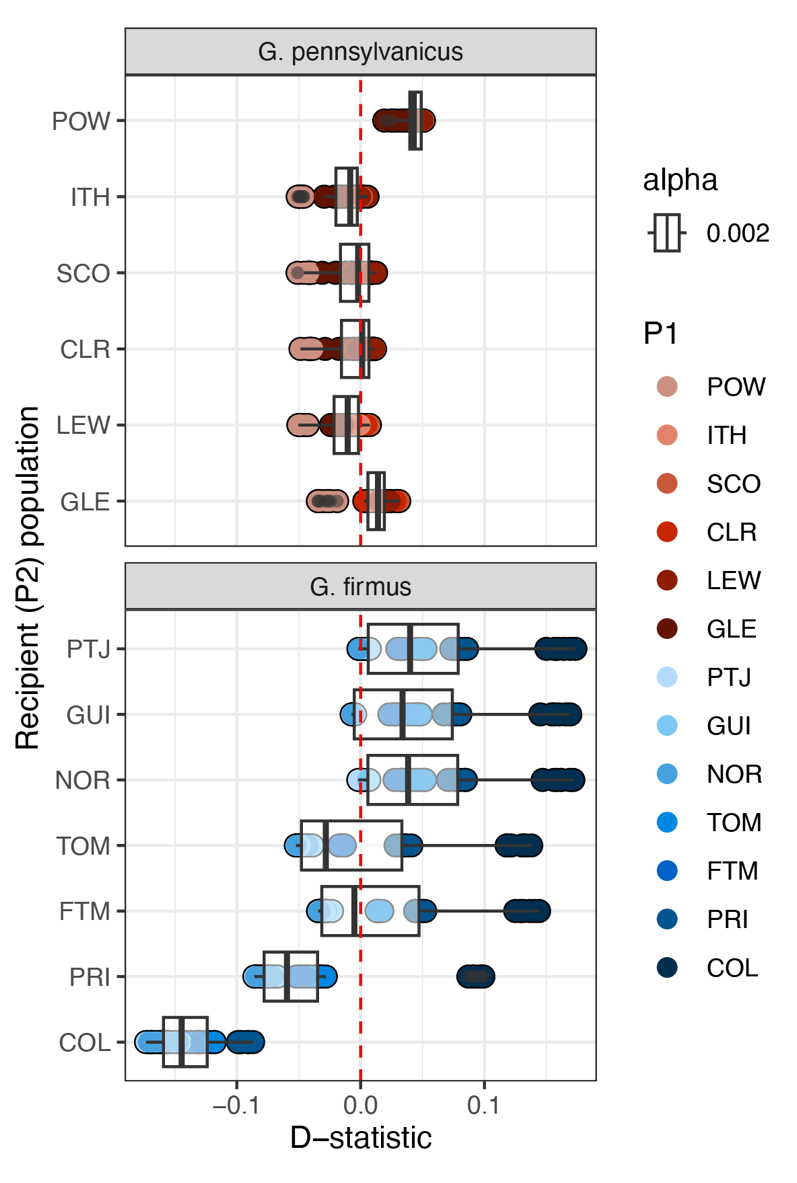

**Figure S2. Tri-population D-statistics show that some of the populations skew the others to appear more positive or more negative.** Columbia, SC (COL) as P1 skews other *G. firmus* populations to have higher D-statistics.

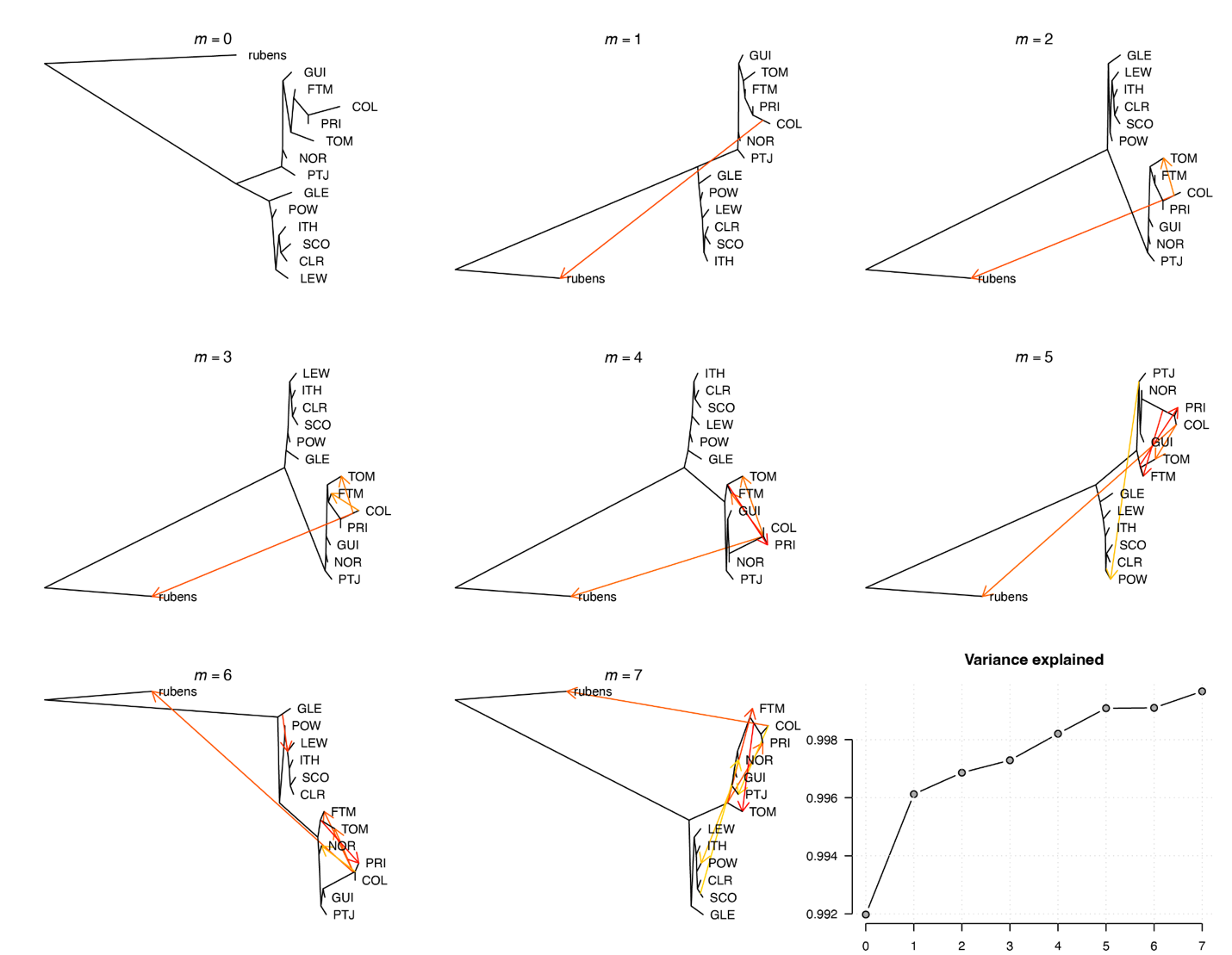

**Figure S3. Potential introgression from a third species in the southern region of the hybrid zone.** The migration event with the most support indicated *G. rubens* received gene flow from southern *G. firmus*. Treemix analysis indicated ~0.4% of the variance could be explained by migration from Columbia, SC (COL) into *G. rubens*. Most of the remaining migration events occurred within *G. firmus*; at *m* = 6, there were two events estimated to have occurred between *G. pennsylvanicus* and *G. firmus*.

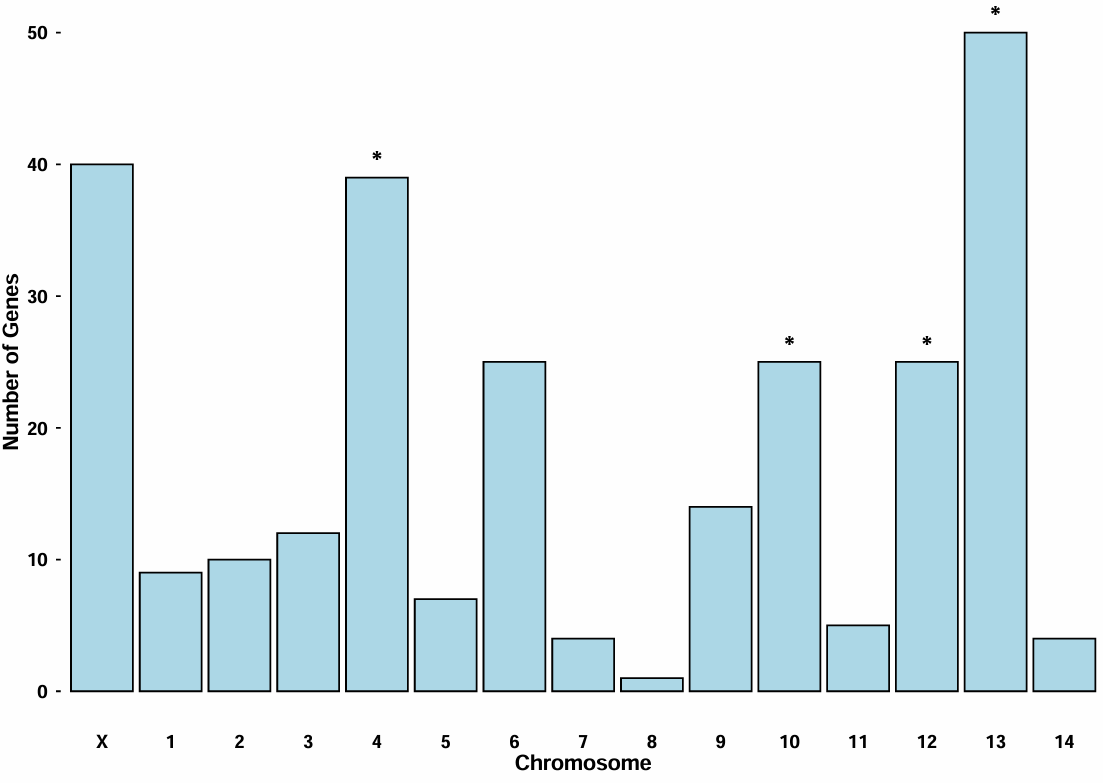

**Figure S4. Overrepresentation of genes intersecting genomic regions of differentiation.** We used a hypergeometric test to assess gene enrichment relative to each chromosome's gene content. Significant chromosomes met a criterion of an FDR-corrected p-value below 0.05. Distribution of genes across each chromosome intersecting divergent loci. Asterisks denote an FDR-corrected p-value below 0.05, hypergeometric test.

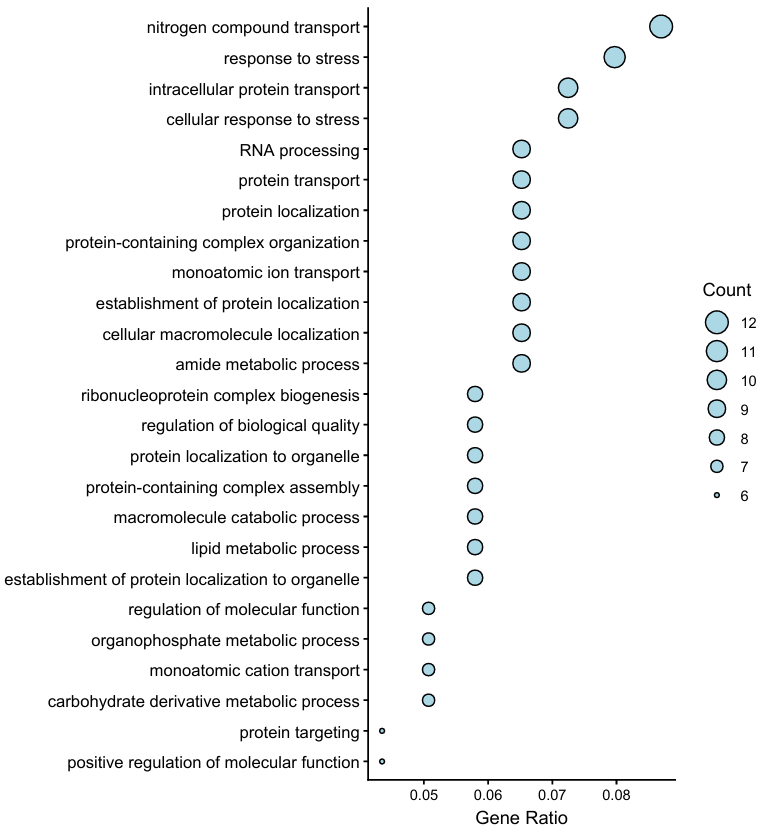

**Figure S5.** Top 25 GO Ontology terms from genes located in regions of differentiation. The figure shows frequently occurring biological processes from gene annotations that intersect windows of the genome exhibiting high divergence (D_a_ outlier windows).

**Table S4.** Genes within D_a_ outlier windows with functional annotations consistent with a role in postmating prezygotic barriers between *G. firmus* females and *G. pennsylvanicus* males.

| Chr | Gene ID | Gene name | Annotation | Potential function connection to reproductive barriers |
| --- | --- | --- | --- | --- |
| 1 | ACWDOJ_g7112 | mei-P26 | Meiotic P26 | Involved in germline development |
| 2 | ACWDOJ_g9259 | R5R35_006055 | Putative accessory gland protein | Secreted male protein involved in postmating response, sperm storage and fertilization |
| 4 | ACWDOJ_g14063 | R5R35_013417 | Putative accessory gland protein | Secreted male protein involved in postmating response, sperm storage, and fertilization |
| 4 | ACWDOJ_g14089 | R5R35_013397 | Putative accessory gland protein | Secreted male protein involved in postmating response, sperm storage and fertilization |
| 4 | ACWDOJ_g13919 | CES5A_11 | Carboxylesterase 5A | Secreted enzyme commonly associated with seminal fluid |
| 4 | ACWDOJ_g13978 | CES5A_14 | Carboxylesterase 5A | Secreted enzyme commonly associated with seminal fluid |
| 4 | ACWDOJ_g14701 | R5R35_006162 | Neutral alpha-glucosidase AB | Mammalian sperm maturation |
| 4 | ACWDOJ_g14061 | NA | Putative bED-type domain-containing protein | Potential secreted protein |
| 4 | ACWDOJ_g14512 | R5R35_007833 | Putative bED-type domain-containing protein | Potential secreted protein |
| 4 | ACWDOJ_g13921 | CNGB1 | cyclic nucleotide-gated channel beta | Sperm chemotaxis, sperm activation, reproductive signaling |
| 5 | ACWDOJ_g13614 | CACNA2D4_3 | Voltage-gated calcium channel auxiliary subunit | Sperm activation, egg activation, fertilization signaling |
| 5 | ACWDOJ_g13615 | CACNA2D4_6 | Voltage-gated calcium channel auxiliary subunit | Sperm activation, egg activation, fertilization signaling |
| 6 | ACWDOJ_g10196 | R5R35_004573 | Putative accessory gland protein | Secreted male protein involved in postmating response, sperm storage and fertilization |
| 6 | ACWDOJ_g9958 | CTL6 | C-type lectin | Possible seminal immune protein; could mediate sperm recognition, glycoprotein binding, or female postmating immune response |
| 9 | ACWDOJ_g371 | Putative myrosinase 1 | Glycosidase-like enzyme | Possible secreted reproductive protein |
| 9 | ACWDOJ_g3717 | NA | Putative U-reduvitoxin-Pr11a | Small secreted peptide |
| 9 | ACWDOJ_g3678 | SLC9A1_1 | Sodium/hydrogen exchanger 1 | Potentially involved in sperm activation, motility and viability |
| 9 | ACWDOJ_g3687 | LRP6_1 | Low-density lipoprotein receptor-related protein    6 | Component of Wnt signaling, potentially involved in female reproductive tract development, ovary function, oocyte development |
| 9 | ACWDOJ_g3724 | SPCS1 | Signal peptidase complex | Secretory pathway component |
| 10 | ACWDOJ_g16582/ACWDOJ_g16583/ACWDOJ_g16585 | Tcjhe | Juvenile hormone esterase | Secreted esterase; candidate egg-laying and female postmating response; plausible seminal-fluid component |
| 10 | ACWDOJ_g16800 | NA | Hemolymph lipopolysaccharide-binding protein | Possible seminal immune protein; potential reproductive immune protein |
| 10 | ACWDOJ_g16586 | CngA | cyclic nucleotide-gated channel | Sperm chemotaxis, sperm activation, reproductive signaling |
| 12 | ACWDOJ_g5677 | R5R35_005314 | Putative accessory gland protein | Secreted male protein involved in postmating response, sperm storage and fertilization |
| 12 | ACWDOJ_g5678 | Putative phospholipase A1 | Secreted phospholipase | Candidate seminal fluid protein |
| 12 | ACWDOJ_g5670 | CG5065 | Fatty acyl-CoA reductase | Possible reproductive gland lipid metabolism |
| 12 | ACWDOJ_g5725 | R5R35_003921 | Ig-like domain-containing protein | Potential reproductive tract interaction protein |
| 12 | ACWDOJ_g5672 | Cfor_08049 | cilia- and flagella-associated protein | Sperm flagella |
| 12 | ACWDOJ_g5675 | SPCS2 | Signal peptidase complex | Secretory pathway component |
| 13 | ACWDOJ_g3979/ACWDOJ_g3980 | R5R35_007406 | Attacin C-terminal domain-containing protein | Possible seminal immune protein - antimicrobial peptide-like |
| 13 | ACWDOJ_g3950 | Kr-h1 | Downstream effector of juvenile hormone | Potentially involved in reproductive maturation, egg development, ovary physiology and female postmating response |
| 13 | ACWDOJ_g3981 | Notch (N) | Putative neurogenic locus Notch protein | Potentially involved in follicle development, oogenesis, reproductive tract development |
| 13 | ACWDOJ_g4186 | Mmp1_4 | Matrix metalloproteinase 1 (Mmp1) | Can remodel reproductive tissues and influence immune responses after mating |
| 14 | ACWDOJ_g6378/ACWDOJ_g6379 | EbpIII | Putative ejaculatory bulb-specific protein 3 | Transferred during mating and interacts directly with the female reproductive tract |
| X | ACWDOJ_g918 | R5R35_008727 | Putative accessory gland protein | Secreted male protein involved in postmating response, sperm storage and fertilization |
| X | ACWDOJ_g937 | Nmdar1 | Putative glutamate [NMDA] receptor subunit 1 | Possible reproductive signaling |
| NA | ACWDOJ_g1498 | PIWIL2 | Piwi-like protein 2 | Involved in germline development and spermatogenesis |

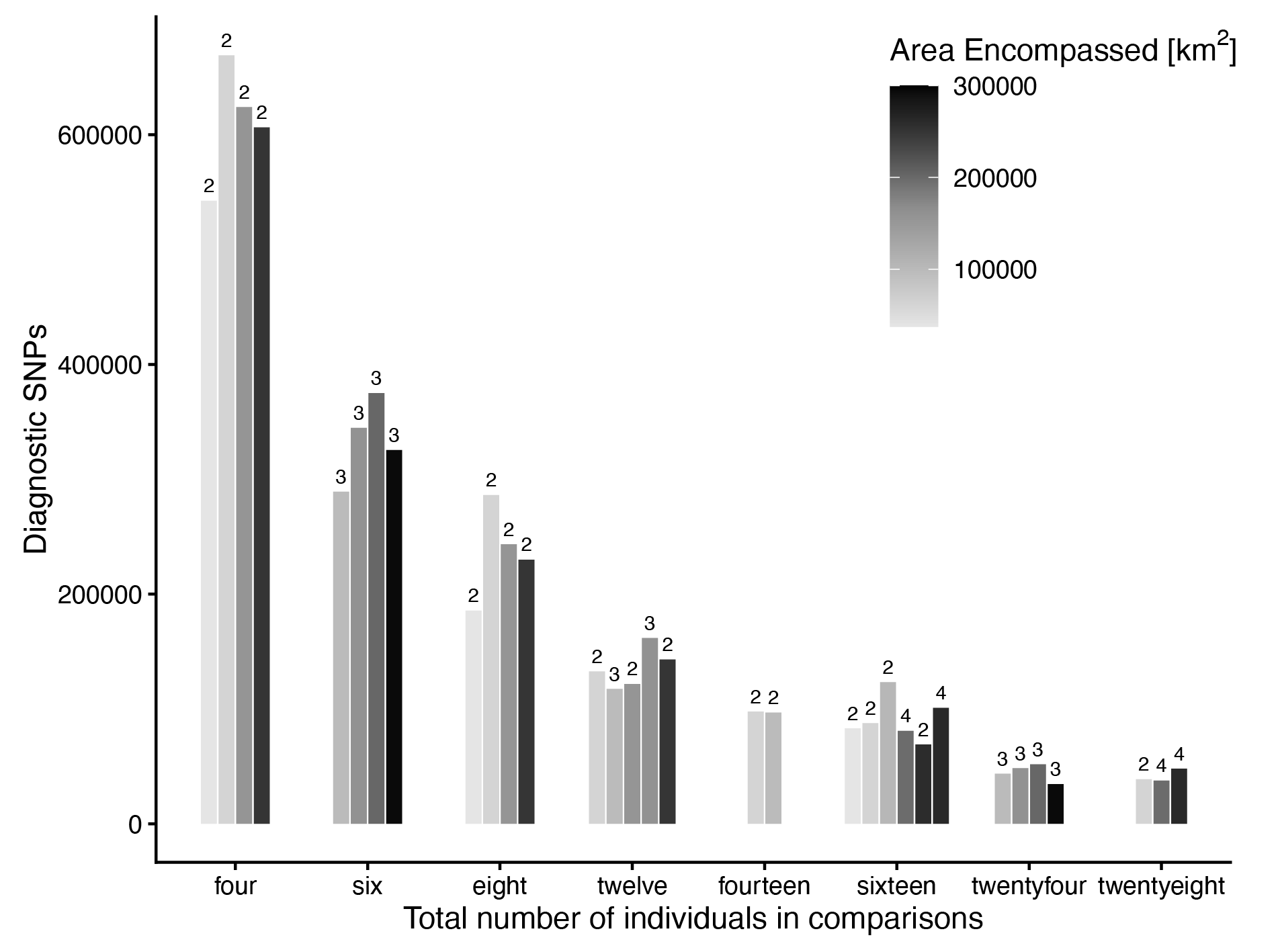

**Figure S6. When controlling for the number of individuals, there is no clear trend with the sampled geographic area or the number of sampling locations included per species (values above the bars).** We used different sets of sampling locations and different subsets of individuals from those locations to identify diagnostic markers (i.e., markers fixed for one allele in one group and the opposite allele in the other group) to simulate different sampling strategies around the hybrid zone. The area encompassed (bar shading) is the number of square kilometers within the polygon created by the sampling locations.

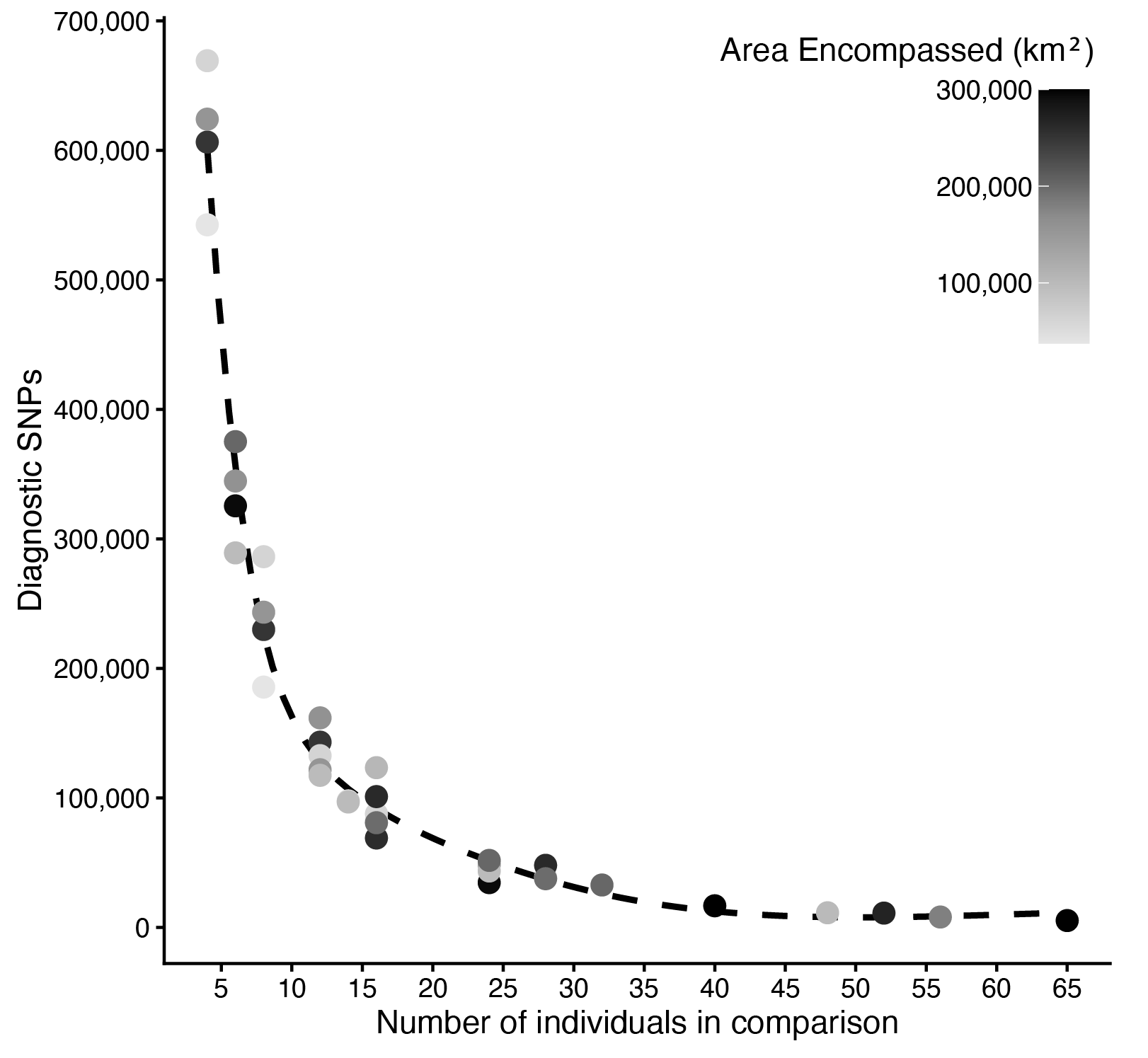

**Figure S7. Number of diagnostic markers (SNPs with fixed opposite alleles) between *G. pennsylvanicus* and *G. firmus* under different sampling strategies.** Each point represents a set of diagnostic markers derived from different individuals and sampling locations. Point shading represents the area within the polygon formed by the included sampling locations, with darker shading indicating a larger geographic area. The geographic distribution of sampling locations had little effect on detecting diagnostic markers, whereas the number of individuals had the greatest impact.

**Alt text:** Scatter plot showing the relationship between the number of individuals in a comparison and the number of diagnostic SNPs. The number of diagnostic SNPs decreases sharply as sample size increases, from roughly 670,000 SNPs at 4 individuals to fewer than 10,000 at 65 individuals. Points are shaded from light to dark according to the area encompassed, ranging from about 50,000 to 300,000 km². A dashed black curve shows the overall declining trend.
